# Temporal dynamics of the competition between scene and people valence during complex social scene judgments

**DOI:** 10.64898/2026.12.01.770479

**Authors:** Elahe’ Yargholi, Timothée Maniquet, Joost Vennekens, Jan Van den Stock, Hans Op de Beeck

## Abstract

Understanding the emotional meaning of social interactions requires integrating information conveyed by the scene context with that expressed by the people depicted. We investigated this integration using images of social interactions in emotional settings, such as weddings. Across the stimulus set, the valence of the people was partly dissociated from the valence of the context, e.g. crying individuals at a wedding. Here we investigate how the competing sources of information influence judgments over time. To address this question, we employed continuous mouse tracking while participants evaluated image valence and compared mouse-trajectory deviation with behavioral annotations and fMRI-based valence predictions. In congruent trials, trajectory divergence was associated with scene, people and image valence. In incongruent trials, divergence was initially related to scene valence, followed by later associations with people and image valence. For congruent images, comparisons with neurally predicted valence showed the best predictions from mid- and high-level regions. For incongruent stimuli, scene-valence predictions from low-level visual ROIs peaked early, while predictions of people and image valence peaked later and were related to mid- and high-level ROIs, respectively. These findings demonstrate the competition over time between contextual and person-based affective cues during social scene judgments.

## Introduction

Understanding the emotional meaning of social scenes requires integrating information from multiple sources. Affective judgments may draw on the scene context, objects, actions, body language, and facial expressions. This integration is especially important when different cues convey conflicting emotional information. For example, a smiling person at a funeral or a crying person at a wedding create a conflict between the valence implied by the scene context and the valence expressed by the people. In these situations, scene- and person-related information must be evaluated and weighted before a final judgment is reached. Experimental work has shown that the same facial configuration can convey different emotions and affective values depending on its surrounding affective context ^1–3^. Therefore, studying incongruent stimuli provides an opportunity to investigate how competing sources of affective information contribute to the formation of a decision.

Research on valence appraisal has often focused on isolated cues, particularly facial expressions, although a substantial literature demonstrates that contextual information shapes emotion perception ^3–10^. Building on this work, we recently developed a set of naturalistic stimuli depicting human social interactions in emotionally loaded scene contexts. The valence of the depicted people and the valence of the scene context were partially dissociated, allowing these sources to be either congruent or incongruent and enabling us to examine their relative contributions to whole-image judgments.^11^.

In Yargholi et al. ^11^, behavioral annotations indicated that the valence of the whole image was more strongly related to the valence of the depicted people than to the valence of the scene context. Functional MRI suggested that these judgments rely on representations distributed across visual and higher-level association regions, with critical contributions from mid- and high-level regions when scene and people cues are in conflict. However, neither the behavioral annotations nor the fMRI results revealed how these different sources of information influenced individual judgments over time.

Dynamic accounts of social perception propose that judgments emerge through continuous interactions among partially activated perceptual and conceptual representations ^12^. From this perspective, emotional judgments of complex social scenes may not constitute instantaneous readouts of a single information source but may unfold through competition among contextual and person-based affective cues.

Conventional ratings and button presses capture the outcome of a decision but provide limited information about how competing cues influence the judgment as it develops. Similarly, fMRI due to its low temporal resolution does not directly reveal when scene- and person-related representations become associated with the unfolding response. It therefore remains unclear whether scene and people information simultaneously contribute to decisions on image valence or whether their contribution changes during the evolution of the judgment.

To address this question, we employed continuous mouse tracking during rapid valence judgments of complex social scenes. This method is particularly suited to the present question because attraction toward competing response alternatives and changes in movement direction may reveal the evolving influence of conflicting scene- and person-based affective cues. In mouse-tracking paradigms, participants move a cursor toward their choice (one of several response alternatives) while the movement trajectory is recorded continuously. Unlike discrete responses, these trajectories contain time-resolved information about the development of the decision and can reveal trial-to-trial variability, attraction toward competing alternatives and changes in response direction during an ongoing decision (Dale et al., 2007; Farmer et al., 2007; Freeman et al., 2008, 2010; Freeman & Ambady, 2010; Spivey et al., 2005; Stillman et al., 2018; Wojnowicz et al., 2009). Earlier work also related representational structures derived from mouse-tracking to neural representations measured with fMRI ^13^. More recently, Koenig-Robert et al. (2024) showed that movement-based representations changed over time in parallel with visual representations measured using M/EEG. They also related this correspondence to representations in functionally relevant brain regions measured using fMRI. Similarly, Maniquet et al. (2026) investigated whether responses in category-selective cortical regions predict the temporal evolution of decisions related to object categorization.

Here, we investigated how scene and people valence contribute over time to judgments of the overall valence of complex social scenes. Participants judged the overall valence of congruent and incongruent images by moving the cursor toward a positive or negative response option. We first examined whether the associations with independently annotated scene and people valence changed across the evolving trajectory. Next, we related these behavioral dynamics to neural representations derived from independent fMRI data, asking whether congruency altered the correspondence between movement trajectories and representations in visual, association, and category-selective regions. The results revealed distinct temporal dynamics for congruent and incongruent stimuli, with a greater separation between early scene-related and later person-related influences under incongruence. Together, these findings show that the integration of contextual and person-based affective information unfolds dynamically, particularly when the two sources convey conflicting valence.

## Methods

### Participants

We collected data online from a total of 137 participants (122 females, mean age = 18.70 ± 2.75 SD, range 17-40, 123 right-handed). Participants completed the task in exchange for course credit. The experiment was approved by the ethics committee of KU Leuven and participants signed a digital consent form before starting the task.

### Stimulus set

We used a stimulus set of 48 colorful complex social scenes introduced by Yargholi et al. ^11^. These images depict social interactions in emotionally loaded contexts; four positive (beach, birth, fair and wedding) and four negative scene contexts (funeral, hospital, poverty and war). Across the full set the valence of the people in the scene was partially dissociated from the valence of the scene context, e.g. people laughing at a funeral.

## Motor movement experiment

### Procedure

We used a mouse tracking paradigm to collect time-resolved motor data (Fig. 1A). Participants were asked to decide whether the whole image was negative or positive in valence as fast and accurately as possible. It was noted that valence of the scene context and valence of depicted people are both important and they might be different. Design of the mouse tracking experiment was similar to the procedure used in previous studies ^22,23^. Participants responded by moving their mouse cursor towards a positive or a negative button for their judgement on image valence. Buttons were at the top-left and top-right of the screen. To have the same starting point, each trial started when participants clicked on a start button at the bottom center of the screen. Then a stimulus image appeared on the screen for 1000ms. Participants had to move the mouse toward their selected answer as quickly as possible. To ensure early onset of the movement, trial durations were limited to 1200ms, at which point the task would move on to the starting box of the next trial. Mouse movements were recorded until a response-button click was registered or the trial reached its 1,200 ms time limit. When no response-button click was registered, cursor positions continued to be recorded until the end of the trial. Of the 13,152 possible reaction-time observations in each condition, 5,575 (42.39%) were missing for congruent stimuli and 5,866 (44.60%) were missing for incongruent stimuli. Note that the latest part of the average movement trajectories is mostly based upon the trials in which no response-button click was registered and participants are slow. This might explain why overall average trajectories tend to move back towards the middle. Mean reaction times were calculated using the trials with a response-button click. The full experiment included four runs. In each run, all 48 images were presented once in a random order. Halfway through each run, there was a short break and a notice that button positions were switched to avoid potential confound of motor activity.

**Fig. 1.**
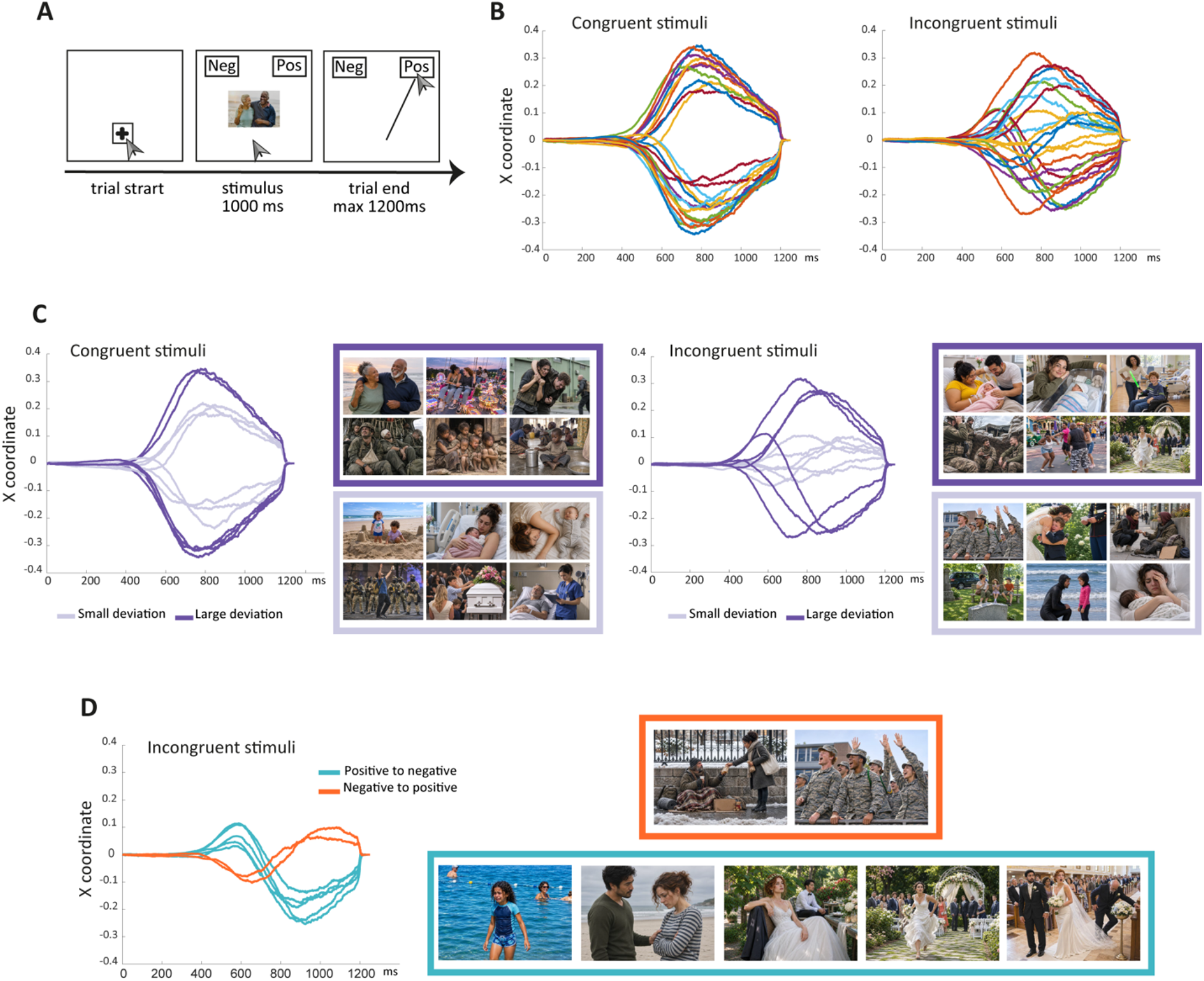
Motor movement as a behavioral response. A, mouse-tracking experiment. B, average horizontal position at each time point across participants. C, stimuli with largest and smallest sum of the absolute deviations of the average trajectories. D, incongruent stimuli with early opposite divergence (original images are replace with a computer generated images to have people unidentifiable).

### Data analysis

Trials were aligned by flipping the x coordinates (horizontal axis) for half-runs, so that all trials could be analyzed assuming the Negative button was on the left and the Positive button on the right of the screen. All x and y coordinates were scaled and standardized according to individual screen sizes to bring all trials into a common space, spanning from -1 to 1 for the x axis (with the starting box roughly at 0, the Negative box roughly at -1, and the Positive box roughly at 1), and from 0 to 1 for the y axis. As a sensitivity analysis, we applied trajectory exclusion criteria adapted from Maniquet et al. (2026). Trials were excluded if the endpoint was less than 0.05 units from the starting box along the normalized vertical axis, if fewer than 10 cursor-coordinate samples were recorded, or if the endpoint was below the starting box. Applying these criteria did not qualitatively change the pattern of results. Therefore, the analyses reported here are based on the full dataset. We computed correlations between annotation data, neural predictions, face or body-related visual features, univariate responses on the one hand and motor movement (the horizontal position or deviation from screen midline and absolute deviation from screen midline) on the other hand, for each point in time. To determine significant correlations, we employed one-sample two-sided t-test against zero at each time point with Monte Carlo TFCE (threshold free cluster enhancement) cluster correction across time (significant time points correspond to corrected statistical values exceeding the threshold of z > 3) ^24^.

### Behavioral annotation data

Behavioral annotations of the stimulus set come from Yargholi et al. ^11^. They asked fifty participants (35 females, 17-20 years of age) to rate scene valence, people valence and valence of the image as a whole. For scene valence, participants were asked to annotate the valence of the scene based on the background, objects in the photo and clothing (everything except body language and facial expression). People valence was defined as the facial and body expressions. To rate the valence of the image as a whole, participants were asked to consider both the scene valence and people valence. All valence sources were rated from 1 for the most negative to 7 for the most positive. We follow their method to use the absolute difference between the scene valence and people valence (incongruence index) to partition the stimuli into congruent and incongruent subsets. Stimuli with an incongruence index larger than the median of the index were labeled as incongruent stimuli and those with an incongruence index smaller than the median as congruent stimuli.

### Face/body-related visual features

For this stimulus set, visual features related to the depicted faces and bodies in the images were quantified ^11^, including the total area of all faces relative to the image area (Face-Area), number of faces (Face-Count), average distance between face pairs relative to the image size (Face-Distance), area of the largest face relative to the image area (Face-Largest), total area of all bodies relative to the image area (Body-Area), number of bodies (Body-Count), area of the largest body relative to the image area (Body-Largest).

### fMRI data

All fMRI data used in this study also comes from the work of Yargholi et al. ^11^. Here we summarize their main methods. Data was collected from 22 participants (10 males, 19-47 years of age) including a main experiment with the same 48 stimuli described above, and a category localizer experiment.

For each participant, the main experiment included 6-8 runs with a rapid event-related design. Stimulus trials began with the stimulus presentation for 1500 ms and were followed by 1500 ms of the fixation point. Subjects were instructed to fixate on the fixation point and, on each trial, rate the valence of the whole image on a scale of 1-4 with a button press. Images were shown at a size of approximately 10 degrees of visual angle. Yargholi et al. ^11^ employed cross-stimulus decoding to predict scene/people/image valence, separately for congruent and incongruent stimuli. At the finest level, they divided cortical regions in 19 ROIs from the Human Connectome Project (HCP)^25^, covering all of cortex except early somatosensory and motor, early auditory, superior parietal. They also clustered the remaining 19 ROIs into three large ROIs that broadly characterize three levels of processing of visual information: low-level (primary visual and early visual), mid-level (dorsal stream visual, Ventral stream visual, MT+ complex and neighboring visual areas, paracentral lobular and mid-cingulate, posterior opercular, auditory association, insular and frontal opercular, medial temporal, lateral temporal, temporo-parieto-occipital junction, inferior parietal), and high-level (premotor, posterior cingulate, anterior cingulate and medial prefrontal, orbital and polar frontal, inferior frontal, dorsolateral prefrontal).

Localizer runs were block-design with five stimulus types: body, face, object, scene, and box-scrambled version of the object images. This data was used to define V1, STS (superior temporal sulcus) and category selective networks (body/face/scene/object networks). Univariate responses of these regions were used to define category-selective voxels.

## Results

### Different continuous movements for congruent and incongruent stimuli

We employed a more sophisticated behavioral experiment than the common annotation/rating experiments, enabling us to look at the evolvement of the decision while it is ongoing. To this end, we designed a mouse-tracking experiment, where participants categorized stimuli as images with positive or negative valence by moving the computer mouse (or their finger on a trackpad) and clicking a button on the screen rather than a key on the keyboard (Fig. 1A). The trajectories of mouse movement serve as a proxy for different states passed till making a final decision. We extracted the horizontal position (x coordinate) of the mouse cursor across time, as it reflects the tendency of participants to choosing either a negative or positive response at every time point during a trial. Fig. 1B shows the average horizontal position at each time point across participants for congruent and incongruent stimuli. There were striking differences in the trajectories between congruent and incongruent stimuli. First, trajectories for congruent stimuli showed much more consistent movement patterns and they split into two relatively clean bundles: one positive-going and one negative-going, with similar timing and shape. In contrast, trajectories for incongruent stimuli were much more variable, spread out, and showed less synchronized movement. Second, for congruent stimuli, most trajectories began to diverge around 400-500 ms while many trajectories of incongruent stimuli showed delayed deviations. Third, trajectories for congruent stimuli reached relatively symmetric positive and negative peaks around 700–900 ms, while trajectories for incongruent stimuli had more variation in peak timing. Some reached large excursions, but others remain smaller or even change the direction midway. For trials with a registered response-button click, the mean response time was 968.73 ms (SE = 2.53 ms) for congruent stimuli and 973.86 ms (SE = 2.61 ms) for incongruent stimuli, a descriptive difference of 5.13 ms.

These initial observations indicated general differences in the temporal organization of the movements. We next explored which stimulus characteristics were associated with larger versus smaller trajectory deviations across the trial. Figure 1C depicts the six stimuli with the largest and the six stimuli with the smallest summed absolute deviations across the entire trial for the participant-averaged mouse trajectories, separately for congruent and incongruent stimuli. Looking more closely at the stimuli that correspond to these trajectories, it seems that the sum of the absolute deviations of the average trajectories is related to the incongruence index and how participants were certain about their decisions. More specifically, for incongruent stimuli, the sum of the absolute deviations of individual subject’s trajectories was significantly correlated with incongruence index (mean correlation = 0.0647, one-sample one-sided t-test p=1.3805e-04) while there were no significant correlations with scene/people/image valence. The sum of the absolute deviations of individual subject’s trajectories was also significantly correlated with Face-Count (mean correlation = 0.0444, one-sample one-sided t-test p=0.0092), Body-Count (mean correlation = 0.0390, one-sample one-sided t-test p=0.0137) and Body-Largest (mean correlation = -0.0296, one-sample one-sided t-test p=0.0483) for congruent stimuli while for incongruent ones, it was significantly correlated with Face-Count (mean correlation = 0.0482, one-sample one-sided t-test p=0.0052), Body-Count (mean correlation = 0.0355, one-sample one-sided t-test p=0.0349) and Face-distance (mean correlation = 0.0533, one-sample one-sided t-test p=0.0026). For both congruent and incongruent stimuli, the sum of the absolute deviations of individual subject’s trajectories was significantly correlated with Face-Count and Body-Count and these could be determining/associated factors for participants’ certainty/confidence in their judgments.

For some stimuli, there were early divergences toward the opposite-to-final response that were later corrected. These early opposite divergences were larger for incongruent stimuli. To detect stimuli with the largest deviation toward the opposite-to-final response before correction, we first quantified the maximum early opposite divergence across congruent stimuli; it was 0.0266 in this dataset which we assume to mostly reflect the noise from the measurement or method. We then detected incongruent stimuli with maximum early opposite divergence larger than 0.0266 (i.e., larger than all congruent stimuli). Fig. 1D shows incongruent stimuli with early positive or negative divergence that were later corrected to opposite directions (negative and positive, respectively).

To examine whether pronounced online correction was associated with greater conflict between scene and people valence, we tested whether the observed stimuli were among the more strongly incongruent images. Based on the incongruence index, these stimuli had a mean percentile rank of 65.22% within the full set of incongruent images. To test whether their incongruent indices were larger relative to the full set, we compared their mean with the null distribution obtained from all possible subsets of seven values drawn from the 24 incongruent stimuli. The one-sided p-value was defined as the proportion of subsets with a mean greater than or equal to the observed subset mean. The observed subset had a mean of 3.1252, compared with 2.6623 for the full set. An exact one-sided test across all 346,104 possible seven-value subsets indicated that the observed subset mean was significantly higher than expected by chance, p=.029.

These complementary analyses described three related aspects of the decision process: the general temporal shape of the trajectories, the magnitude of movement across the trial, and the occurrence of early movements that were subsequently corrected. Overall, the observed patterns suggest that trajectories for congruent stimuli were smoother and more stereotyped, typically rising or falling to a peak before returning toward baseline, whereas trajectories for incongruent stimuli were more irregular. This greater irregularity may reflect increased hesitation, competing response tendencies, or online correction during the response.

### A temporal shift from scene- to people-valence associations in incongruent images

In the motor movement experiment, participants were asked to move their cursor towards their judgement on image valence. Prior behavioral annotations showed that final decisions on image valence rely more on people valence and not the scene valence, in particular when people and scene valence are dissociated as happens in incongruent scenes (Fig. 2A). To understand how the evolution of participants’ decisions about image valence was related to annotations of image, people, or scene valence, we calculated the correlation between the trajectory deviations (horizontal position of each image’s track at each time point) with image/people/scene valence provided by Yargholi et al. ^11^ (Fig. 2B). As Fig. 2B shows, in the congruent condition, correlations with image/people/scene valence increased sharply around 450–600 ms, reached a high plateau around 700–1000 ms. In the incongruent condition, correlation with scene valence increased earlier than correlation with image/people valence; it raised around 450–650 ms but then dropped back toward zero after about 800 ms. Correlations with image/people valence increased later, around 600–800 ms and remain high until the end of the trial. This suggests that when people and scene valence were congruent, they provided similar emotional information. Therefore, scene valence, people valence, and whole-image valence were correlated with the motor movements in a very similar way. However, for incongruent stimuli, participants’ responses are first significantly associated with scene valence (440–839 ms). Associations with image and people valence emerge later, initially overlapping with the scene-valence association and persisting after it subsides. To compare the scene- and people-valence correlations directly, we subtracted each participant’s people-valence correlation from the corresponding scene-valence correlation across the images in each condition and time points. In this direct paired comparison, no scene–people difference was significant for congruent images. For incongruent images, the scene-valence correlation was significantly more positive than the people-valence correlation at 446–672 ms, whereas the people-valence correlation was more positive at 785–1200 ms. (Fig. 2B). Together, these results reveal a temporal shift in the relative associations of mouse movements with scene and people valence in incongruent images, from a more positive association with scene valence early in the response to a more positive association with people valence later.

**Fig. 2.**
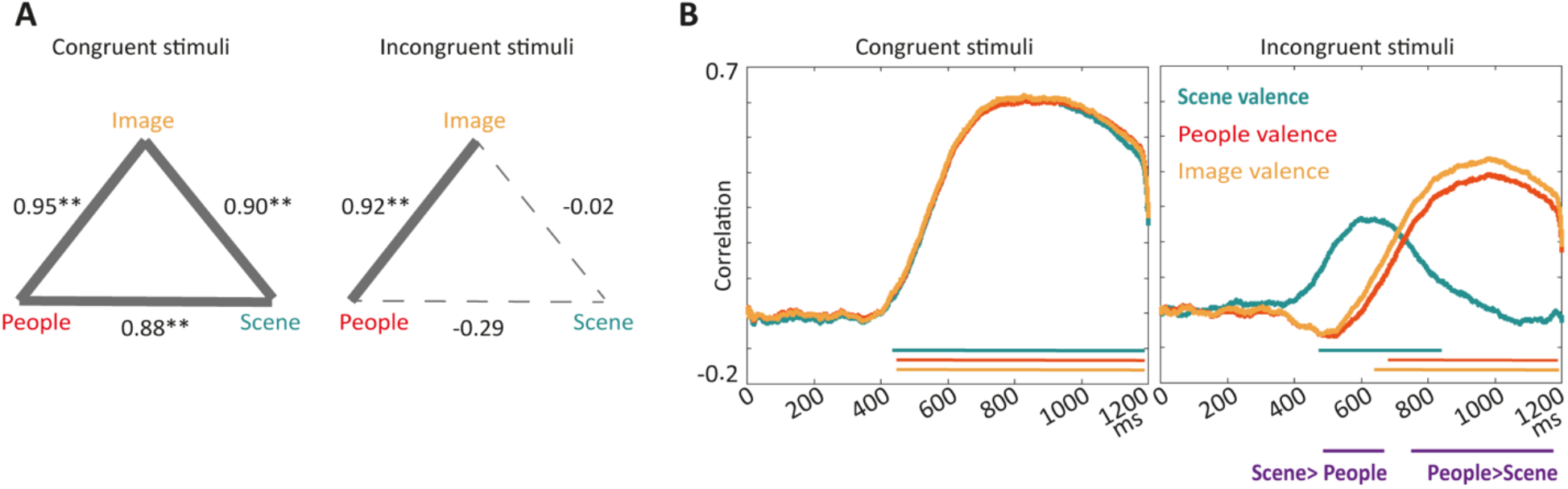
Comparison between continuous motor movements and annotation data. A, correlations between annotations for scene, people and image valence (**significant correlations, p < 0.01, permutation test). B, correlation between behavioral annotations and the horizontal position of trajectories for each image at each time point (horizontal lines indicate timepoints where the correlation is significant). Purple horizontal lines indicate time points at which the scene- and people-valence correlations differed significantly in a direct paired comparison. No significant difference between these correlations was detected for congruent images.

### Relation between neural predictions for valences and decision-related movement trajectories through time

Yargholi et al. ^11^ employed cross-stimulus decoding to predict scene/people/image valence from low/mid/high-level ROIs for congruent and incongruent stimuli. To find out which neural prediction/representation best tracked the participant’s unfolding image-valence judgment over time, and at which processing level, we calculated correlation between neural predictions for image/people/scene valence and the horizontal position of trajectories for each image at each time point (Fig. 3A). For congruent stimuli, there were significant correlations between neural predictions from all ROIs for all three valence types and movement trajectories. More in detail, predictions from mid- and high-level ROIs showed the highest correlation, especially for predicted scene and image valence. These curves were smooth and sustained, suggesting that for congruent stimuli (when scene and people valence agree), neural predictions from higher areas were closely related to the unfolding behavioral trajectories.

**Fig. 3.**
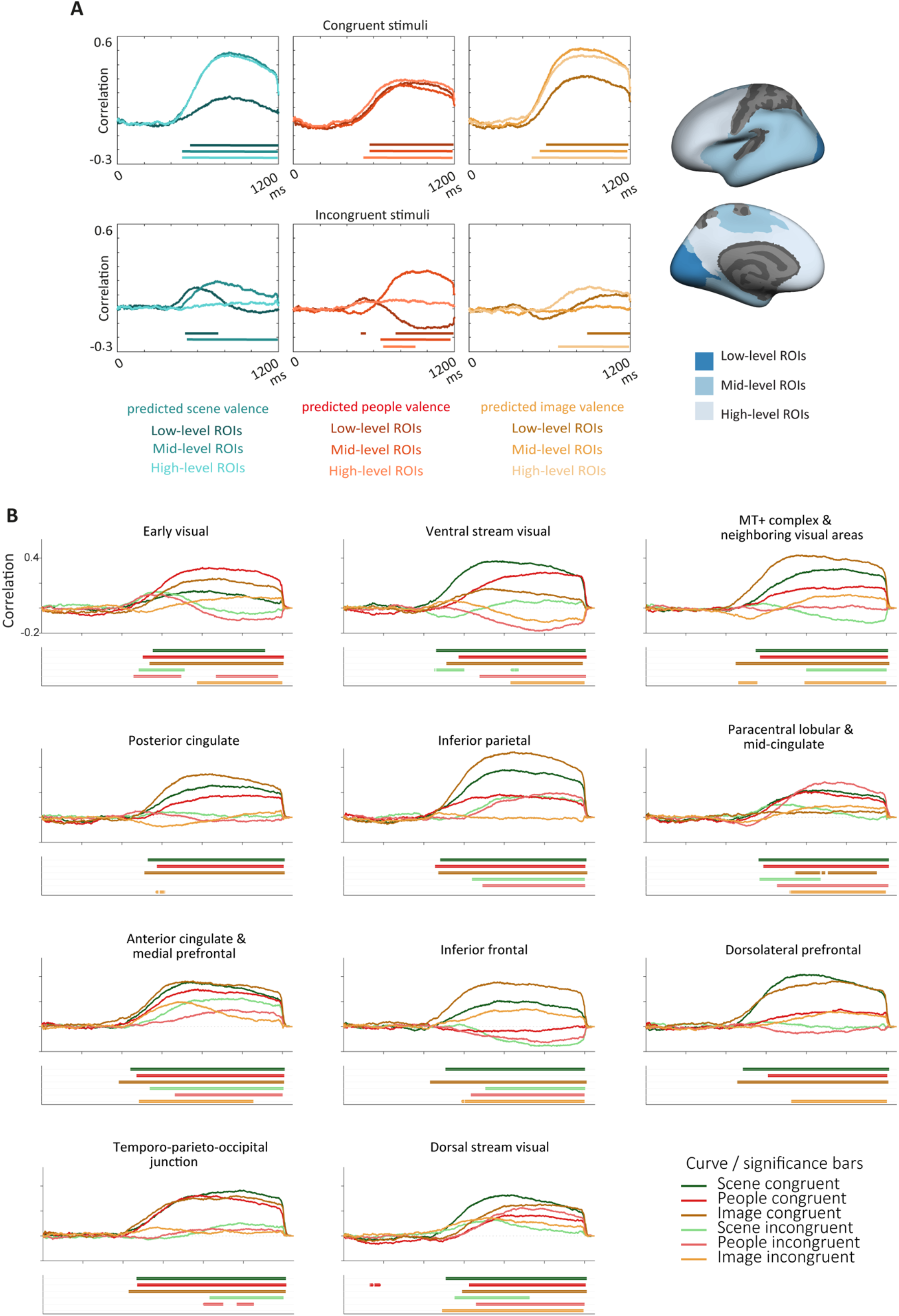
Relation between neural predictions for valences and motor movement through time. A, correlation between neural predictions for image/people/scene valence from low/mid/high-level ROIs (shown on the right) and the horizontal position of trajectories for each image at each time point. B, correlation between neural predictions for image/people/scene valence from HCP ROIs. Colors distinguish valence type and congruency condition. In both panels, colored horizontal bars indicate points with statistically significant correlations and match the colors of the corresponding curves.

For incongruent stimuli, correlations were generally weaker and more variable across time. Neural predictions of different valence types were associated with the movement trajectories at different moments. Correlation with scene valence predictions from low-level visual ROIs peaked at relatively early time points, while people-valence and whole-image-valence predictions derived from mid- and high-level ROIs showed later correlation peaks. These findings suggest that for incongruent stimuli, scene-valence representation from low-level visual ROIs is related to the early parts of movement trajectories, whereas representations in mid- and high-level ROIs are related to the later parts of movement trajectories. This pattern is consistent with the early scene-valence and later people- and image-valence effects shown in Fig. 2B.

To do an anatomical investigation at a finer spatial scale, we also used the predicted scene/people/image from the 11 HCP regions from which the valence predictions significantly correlated with corresponding behavioral annotations (not corrected for multiple comparisons). For each region, the correlation between neural predictions for image/people/scene valence and the horizontal position of trajectories for each image at each time point was computed (Fig. 3B). For congruent stimuli, predictions for scene valence, people valence, and image valence all showed strong, positive, and sustained correlations across many cortical regions. This suggests that when people and scene carry the same emotional meaning, neural predictions/representations derived from multiple regions showed a relatively broad and sustained correspondence with decision-related movement. For incongruent stimuli, the correlations were weaker, more variable, and more region-specific. Correlations with scene valence representation was strongest in medial prefrontal and parietal regions; correlations with people valence representation was strongest in paracentral/mid-cingulate, dorsal-stream, and parietal regions; correlations with image valence representation involved frontal regions but with reduced strength. These findings indicate that, for congruent stimuli, neural predictions from several regions were similarly related to the unfolding movement trajectories, whereas for incongruent stimuli, the strength and timing of this relationship varied more across regions and valence types, tending to be stronger in higher-level regions.

Looking more closely within each brain region, we could see that in some regions, correlations with movement trajectories differed markedly for congruent from incongruent conditions. In temporoparietal junction (TPJ) and posterior cingulate cortex (PCC), congruent and incongruent curves were strongly separated. In TPJ, all congruent curves (correlations with scene/people/image valence representations) raised after around 500 ms and remain strongly positive while incongruent curves were much weaker. Similarly, in PCC, the congruent curves showed positive responses, whereas the incongruent curves were strongly reduced or nearly absent. This suggests that representations of TPJ and PCC for different kinds of valence were related to the movement trajectories in the image valence judgment task for congruent stimuli but not for incongruent ones. In contrast, in inferior parietal, paracentral & mid-cingulate, dorsal-stream visual regions, and inferior frontal cortex, the people-valence curves for congruent and incongruent images were close to each other. This suggests that in these regions, representation for people valence was related to the movement trajectories in the image valence judgment task relatively independent of whether the image was congruent or incongruent.

### Relation between univariate responses of category-selective regions and decision-related movement trajectories through time

In a recent study Maniquet et al., 2026 ^23^ showed that univariate activity in category-selective patches of cortex was correlated with categorization behavior (motor movement) for face, body, object and scene stimuli. In addition, Yargholi et al. ^11^ observed that univariate activity in scene-selective regions and in V1 was correlated specifically with scene valence, with larger activity for images with more negative scene valence. Thus, we hypothesized that univariate activity in these regions might also be related to decision-related movement trajectories in the current study. We extracted the univariate activity of V1, STS and category-selective networks (body/face/scene/object networks) in the dataset of Yargholi et al. ^11^ and calculated the correlation between these univariate responses and the horizontal position of trajectories for each image at each time point. As visualized in Fig. 4A, V1 and scene network show a negative correlation for both congruent and incongruent stimuli, with the difference that the effects are stronger and more sustained for congruent stimuli. The body-selective network has a much stronger correlation for congruent images than incongruent while the object-selective network shows a much more prominent correlation for the incongruent stimuli. Across portions of the trajectory, the face-selective network and STS showed an apparent reversal in the direction of their relationships with movement: the mean correlations were negative for congruent images and positive for incongruent images (Fig. 4A). We tested the condition difference directly using the participant-level incongruent-minus-congruent correlation curves. After TFCE correction across time, the correlation was more positive for incongruent than congruent images in STS at 635-1200 ms and in the face-selective network at 522-1200 ms. The largest observed mean difference was 0.352 in STS at around 1090 ms (congruent mean rho = -0.225; incongruent mean rho = 0.127) and 0.313 in the face-selective network at around 751 ms (congruent mean rho = - 0.125; incongruent mean rho = 0.188). This suggests a very different use of people-related cues as represented in these two regions when the emotional meaning of the scene and people conflict.

**Fig. 4.**
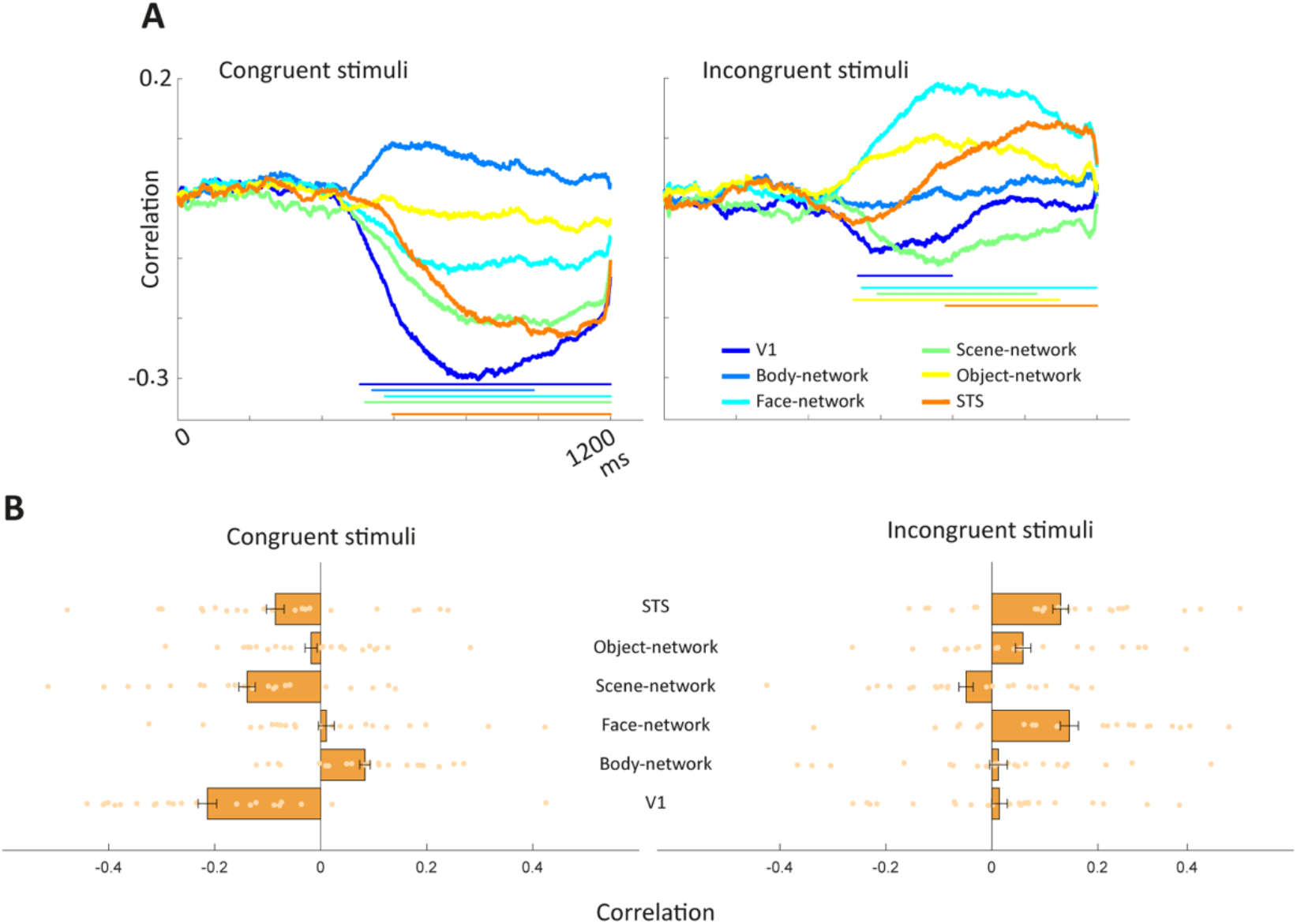
Relation between univariate response of category-selective regions and behavioral responses in valence judgement. A, correlation between these univariate responses and the horizontal position of trajectories for each image at each time point (horizontal lines indicate timepoints where the correlation is significant). B, correlation between these univariate responses and annotated image valence for each image.

These results are highly consistent with the correlation between behavioral annotations (image valence) and univariate activity of category-selective regions (Fig. 4B). Although the two analyses differ in their statistical approach and the behavioral measures come from different datasets and samples, the direction of the effect with annotations closely matches the dominant direction of the correlations with movement trajectories. This convergence supports the robustness of the observed congruency-dependent Image-valence effects.

### Relation between Face/body-related visual features and decision-related movement trajectories through time

How can we explain the observed relations between univariate responses of category-selective regions and decision-related movement? The stimulus set was composed of social scenes and each image depicted at least two people i.e., there were faces and bodies in all stimuli. Yargholi et al. ^11^ reported that the visual features of depicted faces/bodies (Face-Area, Face-Count, Face-Distance, Face-Largest, Body-Area, Body-Count, Body-Largest) have a marked influence upon the neural responses in category-selective brain regions while there were no significant correlations between these features and scene/people/image valence in behavioral annotations. Here we tested whether these visual features are related to the decision-related movement trajectories. Correlation between face/body-related visual features and the horizontal position of trajectories was computed for each image at each time point (Fig. 5). This analysis resulted in distinct temporal profiles for congruent and incongruent stimuli.

**Fig. 5.**
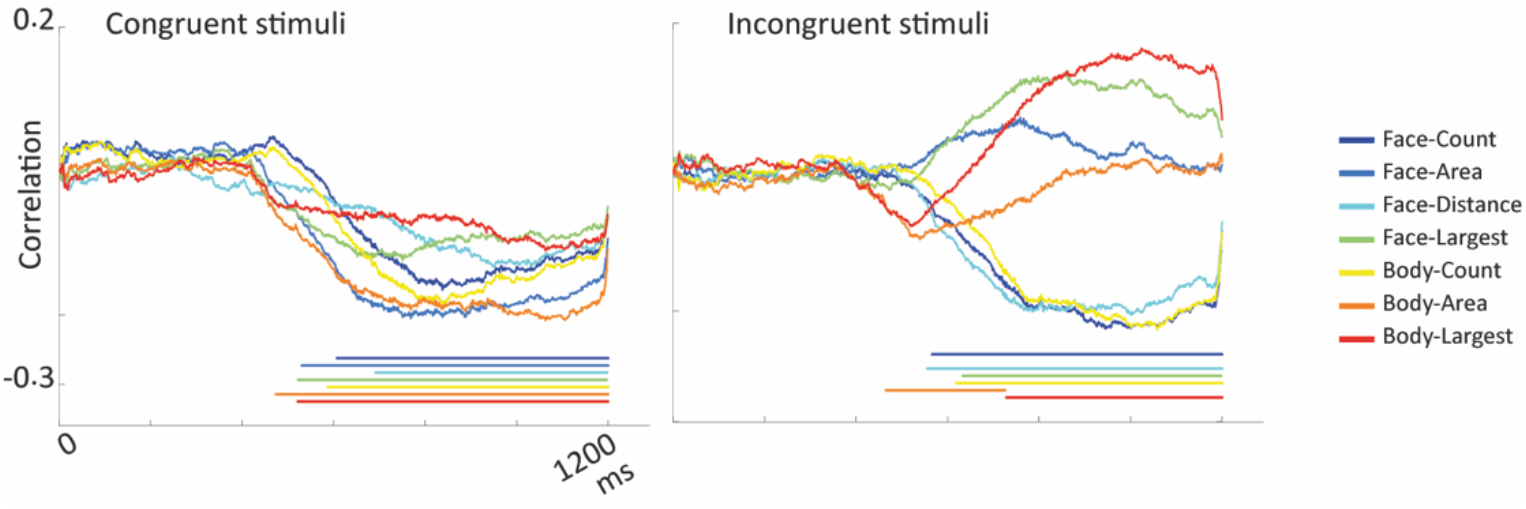
Relation between face/body-related visual features and motor movement through the time. Correlation between face/body-related visual feature and the horizontal position of trajectories for each image at each time point (horizontal lines indicate timepoints where the correlation is significant).

For congruent stimuli, correlations were initially close to zero but became increasingly negative from approximately the middle of the trial onward. This pattern was strongest for Face-Count, Face-Area, Body-Count, and Body-Area, and remained significant over an extended period. Thus, the trajectories move more towards the positive valence response when an image has less faces and bodies that occupy a smaller area in the image. For incongruent stimuli, the correlations diverged across visual features. Face-Count, Face-Distance, and Body-Count became strongly negative, whereas Face-Largest and Body-Largest became positive later in the trial. Face-Area showed a weak positive correlation and Body-Area a weak negative correlation. Thus, for incongruent stimuli, different properties of the depicted faces and bodies were related to movement trajectories in opposing directions, indicating a more differentiated relationship between visual stimulus structure and decision-related movement.

## Discussion

By using stimuli in which scene context and person-related valence information were either congruent or incongruent, we were able to examine how these sources interact over time during the evaluation of complex social scenes. Across several complementary analyses, congruent and incongruent stimuli showed distinct relationships between continuous movement trajectories and both stimulus properties and neural representations. Congruent scenes elicited relatively stereotyped and coherent movement trajectories, broad correspondence between movement and independent valence annotations and sustained relationships with neural representations across several cortical regions. Incongruent scenes, by contrast, produced more variable trajectories, more frequent early movements toward the response opposite to the final choice, temporally differentiated relationships with independent valence annotations, and more heterogeneous relationships with neural representations across cortical regions. Scene valence was most strongly associated with earlier periods of the developing response, whereas people and image valence became more prominent later. Congruency also modulated the relationship between movement trajectories and univariate activity in category-selective networks while these effects were themselves related to the number, size, and spatial configuration of faces and bodies in the stimulus images. Together, these findings indicate that valence judgment of complex social scenes is related to a dynamic interaction between contextual meaning and socially relevant information which is reflected in distributed neural representations. We discuss these findings in relation to behavioral dynamics, neural representations, and visual scene composition, before considering the study’s limitations.

### Behavioral temporal dynamics of scene and people valence

The movement trajectories provide a behavioral perspective on how conflicting scene and people information relates to the developing judgment. The images that elicited the strongest early movements opposite to the final response had higher scene–people incongruence values than expected by chance. This association suggests that early reversals may partly reflect competition among response tendencies during a developing judgment. Such an interpretation is consistent with dynamic accounts of person perception ^12^ and with evidence that perceptual decisions can be revised during an ongoing movement ^26,27^.

Alongside these early reversals, summed absolute horizontal deviation was also associated with the incongruence index and aspects of face and body composition. This measure summarizes absolute horizontal displacement from the starting position over the analysis window. One possibility is that variation in this measure partly reflects differences in decision confidence. Dotan et al., 2018 found that finger speed tracked confidence, while horizontal deviation reflected evidence accumulation. Their task and movement measures differ from the present mouse-tracking paradigm, in which participants judged the valence of complex social scenes. Whether confidence also contributes to variation in summed absolute horizontal deviation in this setting remains an open question. Because confidence was not measured here, this interpretation requires direct testing using trial-wise confidence ratings, complemented by computational decision models.

The comparison with independent valence annotations helps clarify the affective information associated with these movement dynamics. For incongruent stimuli, scene valence was related to movement relatively early, whereas people and whole-image valence showed later and more sustained relationships. This finding extends our previous observation that final whole-image ratings were more strongly associated with people valence than with scene valence. Previous work has shown that facial expressions, body postures, and background scenes exert both independent and interactive effects on emotion categorization of the depicted person with facial and body expressions more influential than scene ^9^. A recent meta-analysis further demonstrated that faces and visual context mutually influence emotion labeling, with larger effects for emotionally incongruent pairings and modulation by relative cue clarity ^10^. ERP evidence also indicates that emotional scene context can modulate early stages of facial-expression processing ^29^. The present study adds a temporal perspective by characterizing how associations between scene, people, and whole-image valence and continuous movement trajectories evolve during whole-image valence judgments. The weaker relationship between scene valence and the final judgment therefore does not imply that contextual information is ignored. Rather, scene valence may contribute to the initial development of the response, while person-related information becomes more strongly associated with the later trajectory and final choice. It is not possible to detect this temporal differentiation under congruence since both sources are highly correlated. Under incongruence, their distinct relationships with the response become visible because they favor different final judgments.

One possible perspective on this temporal pattern is provided by coarse-to-fine accounts of visual perception, which propose that relatively coarse information can support an initial interpretation that is subsequently refined by more detailed information ^30^. In the present study, the earlier association with scene valence and the later, partly overlapping associations with people and whole-image valence may reflect changes in the relationship between contextual and person-related information and the developing response. This interpretation does not require the two sources of information to be processed in strictly sequential stages: they may be processed in parallel and interact. Coarse-to-fine processing is also discussed in terms of spatial frequency, but scene and people information should not be equated with low and high spatial frequencies, respectively, because both can be conveyed across a range of spatial scales ^31,32^. As spatial frequency and individual social cues were not independently manipulated in the present study, this interpretation remains tentative.

### Neural representations associated with evolving valence judgments

When relating this behavioral pattern to the neural findings, the temporal order observed in the mouse trajectories should not be equated directly with the timing of the underlying neural processes. Motor trajectories reflect the combined effects of perceptual processing, decision formation, and motor transformation and may lag the neural representations on which they depend. Koenig-Robert et al., 2024 identified a temporal delay between movement trajectories and corresponding time-resolved neural representations. Therefore, the current results show a temporal ordering in the behavioral expression of scene- and people-related information, but they do not establish the precise onset of the underlying neural processes. The persistence of an association in the mouse trajectory indicates how long information is expressed in behavior. It does not specify the duration of the underlying neural representation: a transient neural signal may have a sustained influence on the developing response, while ongoing neural processing may not be continuously expressed in movement. Moreover, the fMRI-derived valence predictions are stimulus-level estimates; the time axis in the present comparison comes from the mouse response. Simultaneous EEG or MEG and movement recordings, together with models of the neural-to-motor transformation, could test the onset and persistence of scene- and people-related representations.

The correspondence between movement trajectories and fMRI-derived valence predictions links this behavioral differentiation to representations distributed across the cortical hierarchy. For congruent stimuli, neural predictions of scene, people, and whole-image valence from low/mid/high-level regions were positively related to the movement trajectories. The similarity across valence types is consistent with the results of comparisons between behavioral annotations and trajectories observed for these images. When different components of an image convey the same emotional meanings, representations derived from several cortical levels may converge and result in broad and sustained correspondence with the behavioral response. For incongruent stimuli, the neural-movement correspondence was weaker, more temporally variable, and more dependent on both valence type and cortical processing level. Scene-valence predictions from low-level visual regions were most strongly related to earlier periods of the trajectory, whereas people- and whole-image-valence predictions from mid- and high-level regions showed stronger relations later. This pattern is consistent with the timing observed with the behavioral annotations: both analyses indicate a relatively early association with scene-related information and later associations with person-related and integrated whole-image valence. Their convergence strengthens the interpretation that the behavioral relevance of these information sources changes during incongruent judgments.

Within this distributed pattern, the temporoparietal junction and posterior cingulate cortex showed a pronounced separation between congruent and incongruent conditions. It seems that valence predictions derived from TPJ and PCC are more closely aligned with the evolving judgment when the affective meaning conveyed by the people and the context is coherent. When these sources conflict, predictions derived from these regions may correspond less closely to the developing whole-image valence response. This weaker correspondence does not necessarily imply reduced regional engagement during incongruent judgments. Müller et al., 2011 found greater right TPJ activation for emotionally incongruent than congruent face–sound combinations. Ebisch et al., 2016 found greater PCC activation for congruent than incongruent combinations of observed tactile events and facial expressions, both presented visually, demonstrating a congruency effect between different social-affective cues within the same sensory modality. These findings provide context for two possible interpretations. The greater TPJ activation reported by Müller et al., 2011 may reflect increased integrative or attentional demands when affective cues across modalities conflict. Such recruitment could coexist with less consistent correspondence between decoded valence and the developing response, although whether similar processes contribute to judgments of complex visual scenes remains uncertain. For PCC, previous congruence effects are compatible with a contribution to processing coherent social-affective information, which might support closer correspondence with the developing valence judgment. These interpretations remain hypotheses, because the present analysis measures valence–movement correspondence rather than regional recruitment or the processes underlying it. The present results do not demonstrate that TPJ or PCC explicitly detect emotional incongruence. Instead, the data identify these regions as candidates in which the correspondence between regional valence predictions and behavior may depend on the coherence of the broader social scene.

In contrast, people-valence predictions in inferior parietal, paracentral and mid-cingulate, dorsal-stream visual, and inferior frontal regions showed more similar temporal relationships with behavior across congruent and incongruent stimuli. This relative stability suggests that representations related to the valence of depicted people may remain behaviorally relevant in these regions even when the emotional meaning of the surrounding context changes. Previous studies have linked inferior parietal and inferior frontal regions to action observation ^35^, and inferior parietal regions specifically to the processing of emotional body expressions ^36^.

Related evidence links dorsal visual regions to the processing of emotionally arousing naturalistic stimuli ^37^ and mid-cingulate cortex to interactions between emotional information and motor responses ^38^. These functions motivate the hypothesis that person-related cues with relevance for action contribute to this relative stability across congruency conditions.

Taken together, these finer-grained regional analyses further indicated that congruent stimuli were characterized by broad and sustained correspondence between valence predictions and behavior, whereas incongruent stimuli produced a more regionally differentiated pattern. This pattern cannot be reduced to a uniform progression from low- to high-level cortex. This regional heterogeneity is theoretically important. It suggests that incongruence does not simply increase or decrease the correspondence between valence information and behavior. The strength and time course of neural prediction–movement correlations varied across brain regions, valence types and congruency conditions. The neural basis of whole-image valence judgment therefore appears to be distributed and dependent on whether the available cues converge or compete. This pattern is more consistent with a dynamic representational account than with a model in which whole-image valence is computed in a single region or emerges through a fixed sequence of processing stages. This interpretation is in line with the dynamic interactive theory of person construal ^12^ and the network model of emotion ^39^, which emphasize evolving interactions among multiple information sources and distributed brain systems.

Complementing these multivariate findings, the univariate category-selective network analysis revealed some of the strongest differences between congruent and incongruent stimuli. The reversal in the relationship between movement and activity in face-selective cortex and superior temporal sulcus is unlikely to reflect a general increase in the contribution of category-selective regions for incongruent images, because the different networks showed distinct congruency effects. This result motivates a more specific account of how context and socially informative visual signals may be related to affective decisions.

For STS, Pitcher & Ungerleider, 2021 proposed a third visual pathway linking early visual cortex to STS via motion-selective regions, emphasizing its contribution to dynamic social perception. Deen et al., 2015 showed that STS contains both functionally selective subregions and regions responsive to multiple types of social information. More specifically, Isik et al., 2017 identified sensitivity to social interactions in a pSTS subregion, while Lee Masson & Isik, 2021 found interaction selectivity during naturalistic movie viewing, even after accounting for other co-occurring perceptual and social features. These findings provide relevant functional context for the present STS associations. One possible interpretation is that the behavioral relevance of socially informative representations increases when the affective meaning conveyed by the people conflicts with the surrounding context (scene- and person-related information are less redundant) and this is consistent with the later association between people valence and the movement trajectories. However, the present correlations do not establish that activity in these regions resolves affective conflict, causes changes in the developing response, or reflects a shift of attention toward faces. Eye tracking and temporally resolved neural measurements would be required to distinguish changes in attentional allocation.

### Visual scene composition and valence judgments

The analyses of face- and body-related visual features provide an additional perspective on how the composition of social scenes is related to the developing valence judgment. When these features were correlated with the signed horizontal position of the movement trajectory, distinct temporal profiles emerged for congruent and incongruent stimuli. Under incongruence, different aspects of the depicted social information were associated with the developing response in different directions. The later positive relationships with the largest face and largest body are compatible with the possibility that visually prominent individuals acquire greater relevance during affective conflict. However, physical prominence should not be equated with social, narrative, or emotional centrality, because these properties were not directly annotated. Barzy et al., 2025 provide relevant evidence that the arrangement of bodies can change perceived valence intensity; their manipulation concerns dyad orientation, rather than the face/body area and count measures used here. Complementary evidence indicates that body arrangement also influences attentional selection and visual exploration: facing body dyads preferentially recruit attention during visual search ^45^, and observers spontaneously prefer looking at facing over non-facing dyads ^46^. Future studies could separately quantify the perceived importance, emotional intensity, gaze relevance, narrative centrality of individuals, dyad orientation and interaction structure. Combining these annotations with measures of visual size and position would help determine whether prominent individuals contribute specifically to resolving affective conflict or whether the observed relationships primarily reflect the perceptual composition of the images.

### Limitations and future directions

These behavioral, neural, and visual-feature associations should be interpreted in light of the stimulus set and study design. Although natural scenes increase ecological relevance, valence, social content and visual composition may covary within the 48-image set. Consequently, the observed correlations do not isolate unique cue contributions or establish causality. The modest number of images also limits the stability of these associations and increases the potential influence of individual stimuli. Furthermore, the movement and fMRI data were collected from independent participant samples, so their correspondence reflects stimulus-level associations across samples and does not establish neural–movement coupling within individuals.

To address these limitations, larger, systematically controlled stimulus sets and models that simultaneously include scene valence, people valence, and visual features could help distinguish their respective associations with behavior. These models could also account for variation across both participants and stimuli to support generalization beyond the sampled participants and images (Judd et al., 2012). Manipulating cue visibility or relative presentation onset, together with within-participant movement and time-resolved neural recordings, would test how the availability of each information source shapes the developing judgment.

Finally, the current stimulus set and task focus specifically on valence and contain a limited range of emotionally defined social contexts. Extending the approach to other affective dimensions, including arousal, threat, ambiguity, and dominance ^47,48^, as well as to discrete emotion categories ^49,50^, would help determine whether the earlier behavioral expression of scene information and later prominence of person-related information are specific to valence judgments or reflect a broader principle of social-scene understanding. It would also be informative to examine whether the same temporal organization occurs in more interactive and dynamic settings, including videos, virtual environments, and real-world social exchanges, connecting this approach to naturalistic social interaction research ^43^.

### Conclusion

The present study demonstrates that the emotional judgment of complex social scenes can be traced through the dynamics of the mouse-tracking response. Emotional congruency was associated with coherent and stereotyped movement trajectories and broad correspondence between neural valence representations and behavior. When people and scene valence conflicted, the behavioral response became more variable and showed a temporal dissociation between an earlier relationship with scene valence and a later, sustained relationship with people and whole-image valence. Multivariate neural predictions and univariate category-selective responses also showed congruency-dependent profiles. Together, these results suggest that judgments of the valence of complex social scenes are dynamically associated with both contextual and socially conveyed affective information, with the relative associations of these two sources changing over time.

## Data availability

The data supporting the findings of this study will be available from the corresponding author upon request after publication.

## Code availability

The code used to reproduce the analyses reported in this study will be made publicly available upon publication.

## Author contribution statement

Conceptualisation: EY, HOB; data curation: EY, TM; formal analysis: EY; methodology: EY, HOB; software: TM; supervision: HOB, JvdS, JV; visualisation: EY; writing - original draft: EY; writing: review & editing: EY, HOB, TM, JvdS, JV.

## References

1. Aviezer, H. et al. Angry, Disgusted, or Afraid?: Studies on the Malleability of Emotion Perception. Psychol. Sci. 19, 724–732 (2008).

2. Van Den Stock, J., Righart, R. & De Gelder, B. Body expressions influence recognition of emotions in the face and voice. Emotion 7, 487–494 (2007).

3. Van Den Stock, J., Vandenbulcke, M., Sinke, C. B. A., Goebel, R. & De Gelder, B. How affective information from faces and scenes interacts in the brain. Soc. Cogn. Affect. Neurosci. 9, 1481–1488 (2014).

4. Aviezer, H., Trope, Y. & Todorov, A. Body Cues, Not Facial Expressions, Discriminate Between Intense Positive and Negative Emotions. Science 338, 1225–1229 (2012).

5. Aviezer, H., Ensenberg, N. & Hassin, R. R. The inherently contextualized nature of facial emotion perception. Curr. Opin. Psychol. 17, 47–54 (2017).

6. De Gelder, B. Towards the neurobiology of emotional body language. Nat. Rev. Neurosci. 7, 242–249 (2006).

7. Kret, M. E. & De Gelder, B. Social context influences recognition of bodily expressions. Exp. Brain Res. 203, 169–180 (2010).

8. Meeren, H. K. M., Van Heijnsbergen, C. C. R. J. & De Gelder, B. Rapid perceptual integration of facial expression and emotional body language. Proc. Natl. Acad. Sci. 102, 16518–16523 (2005).

9. Reschke, P. J. & Walle, E. A. The Unique and Interactive Effects of Faces, Postures, and Scenes on Emotion Categorization. Affect. Sci. 2, 468–483 (2021).

10. Steward, B. A., Mewton, P., Palermo, R. & Dawel, A. Interactions between faces and visual context in emotion perception: A meta-analysis. Psychon. Bull. Rev. 32, 1987–2003 (2025).

11. Yargholi, E., Mertens, L., van Hove, L. I., Gunay, E. M., Vennekens, J., van den Stock, J., Op de Beeck, H. Alignment of human behavior, brain, and AI models in the high-level valence processing of complex social scenes. bioRxiv. 2025 May 8:2025–05.

12. Freeman, J. B. & Ambady, N. A dynamic interactive theory of person construal. Psychol. Rev. 118, 247–279 (2011).

13. Brooks, J. A., Chikazoe, J., Sadato, N. & Freeman, J. B. The neural representation of facial-emotion categories reflects conceptual structure. Proc. Natl. Acad. Sci. 116, 15861–15870 (2019).

14. Dale, R., Kehoe, C. & Spivey, M. J. Graded motor responses in the time course of categorizing atypical exemplars. Mem. Cognit. 35, 15–28 (2007).

15. Farmer, T. A., Anderson, S. E. & Spivey, M. J. Gradiency and visual context in syntactic garden-paths. J. Mem. Lang. 57, 570–595 (2007).

16. Freeman, J. B., Ambady, N., Rule, N. O. & Johnson, K. L. Will a category cue attract you? Motor output reveals dynamic competition across person construal. J. Exp. Psychol. Gen. 137, 673–690 (2008).

17. Freeman, J. B., Pauker, K., Apfelbaum, E. P. & Ambady, N. Continuous dynamics in the real-time perception of race. J. Exp. Soc. Psychol. 46, 179–185 (2010).

18. Freeman, J. B. & Ambady, N. MouseTracker: Software for studying real-time mental processing using a computer mouse-tracking method. Behav. Res. Methods 42, 226–241 (2010).

19. Spivey, M. J., Grosjean, M. & Knoblich, G. Continuous attraction toward phonological competitors. Proc. Natl. Acad. Sci. 102, 10393–10398 (2005).

20. Stillman, P. E., Shen, X. & Ferguson, M. J. How Mouse-tracking Can Advance Social Cognitive Theory. Trends Cogn. Sci. 22, 531–543 (2018).

21. Wojnowicz, M. T., Ferguson, M. J., Dale, R. & Spivey, M. J. The Self-Organization of Explicit Attitudes. Psychol. Sci. 20, 1428–1435 (2009).

22. Koenig-Robert, R., Quek, G. L., Grootswagers, T. & Varlet, M. Movement trajectories as a window into the dynamics of emerging neural representations. Sci. Rep. 14, 11499 (2024).

23. Maniquet, T., Fang, H., Ratan Murty, N. A. & Op De Beeck, H. Can Category-selective Cortex Predict Categorization Behavior? J. Cogn. Neurosci. 38, 1871–1883 (2026).

24. Smith, S. & Nichols, T. Threshold-free cluster enhancement: Addressing problems of smoothing, threshold dependence and localisation in cluster inference. NeuroImage 44, 83–98 (2009).

25. Glasser, M. F. et al. A multi-modal parcellation of human cerebral cortex. Nature 536, 171–178 (2016).

26. Resulaj, A., Kiani, R., Wolpert, D. M. & Shadlen, M. N. Changes of mind in decision-making. Nature 461, 263–266 (2009).

27. Van Den Berg, R., et al. A common mechanism underlies changes of mind about decisions and confidence. eLife 5, e12192 (2016).

28. Dotan, D., Meyniel, F. & Dehaene, S. On-line confidence monitoring during decision making. Cognition 171, 112–121 (2018).

29. Righart, R. & De Gelder, B. Rapid influence of emotional scenes on encoding of facial expressions: an ERP study. Soc. Cogn. Affect. Neurosci. 3, 270–278 (2008).

30. Schyns, P. G. & Oliva, A. From Blobs to Boundary Edges: Evidence for Time- and Spatial-Scale-Dependent Scene Recognition. Psychol. Sci. 5, 195–200 (1994).

31. Awasthi, B., Sowman, P. F., Friedman, J. & Williams, M. A. Distinct spatial scale sensitivities for early categorization of faces and places: neuromagnetic and behavioral findings. Front. Hum. Neurosci. 7, (2013).

32. Goffaux, V. et al. From Coarse to Fine? Spatial and Temporal Dynamics of Cortical Face Processing. Cereb. Cortex 21, 467–476 (2011).

33. Müller, V. I. et al. Incongruence effects in crossmodal emotional integration. NeuroImage 54, 2257–2266 (2011).

34. Ebisch, S. J. H. et al. Integrative Processing of Touch and Affect in Social Perception: An fMRI Study. Front. Hum. Neurosci. 10, (2016).

35. Caspers, S., Zilles, K., Laird, A. R. & Eickhoff, S. B. ALE meta-analysis of action observation and imitation in the human brain. NeuroImage 50, 1148–1167 (2010).

36. Engelen, T., De Graaf, T. A., Sack, A. T. & De Gelder, B. A causal role for inferior parietal lobule in emotion body perception. Cortex 73, 195–202 (2015).

37. Goldberg, H., Preminger, S. & Malach, R. The emotion–action link? Naturalistic emotional stimuli preferentially activate the human dorsal visual stream. NeuroImage 84, 254–264 (2014).

38. Lima Portugal, L. C., et al. Interactions between emotion and action in the brain. NeuroImage 214, 116728 (2020).

39. Pessoa, L. A Network Model of the Emotional Brain. Trends Cogn. Sci. 21, 357–371 (2017).

40. Pitcher, D. & Ungerleider, L. G. Evidence for a Third Visual Pathway Specialized for Social Perception. Trends Cogn. Sci. 25, 100–110 (2021).

41. Deen, B., Koldewyn, K., Kanwisher, N. & Saxe, R. Functional Organization of Social Perception and Cognition in the Superior Temporal Sulcus. Cereb. Cortex 25, 4596–4609 (2015).

42. Isik, L., Koldewyn, K., Beeler, D. & Kanwisher, N. Perceiving social interactions in the posterior superior temporal sulcus. Proc. Natl. Acad. Sci. 114, (2017).

43. Lee Masson, H. & Isik, L. Functional selectivity for social interaction perception in the human superior temporal sulcus during natural viewing. NeuroImage 245, 118741 (2021).

44. Barzy, M., Cook, R. & Gray, K. L. H. Dyad Arrangement Affects Perceived Valence Intensity. Affect. Sci. 6, 504–514 (2025).

45. Papeo, L., Goupil, N. & Soto-Faraco, S. Visual Search for People Among People. Psychol. Sci. 30, 1483–1496 (2019).

46. Goupil, N. et al. Visual Preference for Socially Relevant Spatial Relations in Humans and Monkeys. Psychol. Sci. 35, 681–693 (2024).

47. Cowen, A. S. & Keltner, D. Self-report captures 27 distinct categories of emotion bridged by continuous gradients. Proc. Natl. Acad. Sci. 114, (2017).

48. Fontaine, J. R. J., Gillioz, C., Soriano, C. & Scherer, K. R. Linear and non-linear relationships among the dimensions representing the cognitive structure of emotion. Cogn. Emot. 36, 411–432 (2022).

49. Horikawa, T., Cowen, A. S., Keltner, D. & Kamitani, Y. The Neural Representation of Visually Evoked Emotion Is High-Dimensional, Categorical, and Distributed across Transmodal Brain Regions. iScience 23, 101060 (2020).

50. Keltner, D., Brooks, J. A. & Cowen, A. Semantic Space Theory: Data-Driven Insights Into Basic Emotions. Curr. Dir. Psychol. Sci. 32, 242–249 (2023).

